# Beyond Michaelis–Menten: A Closed-Form Rate Law for Any Number of Enzymes Competing for a Common Substrate

**DOI:** 10.64898/2026.12.14.774061

**Authors:** Sungjin Yang, Kangmin Lee, Ngoc-Ahn Thi Vu, Jung-woo Chae, Sang Kyum Kim, Hwi-yeol Yun, Jae Kyoung Kim

## Abstract

Many drugs and proteins are processed simultaneously by several competing enzymes. Predicting the rate of product formation by each enzyme, which depends on how much substrate it binds, is central to understanding these biochemical reactions. However, determining substrate allocation for *N* competing enzymes is mathematically challenging, as it requires solving a polynomial equation of degree *N* + 1. Conventional approaches, including Michaelis–Menten rate laws, avoid this calculation but can lose accuracy when enzymes bind a substantial fraction of the substrate. Here we derive NtQSSA, a closed-form rate law that approximates substrate allocation with a single quadratic equation for any number of competing enzymes. By exploiting substrate conservation and the geometric structure of the system to constrain the minimax-based approximation, NtQSSA remains accurate across diverse enzyme and substrate concentrations. In metabolic models of 14 drugs, NtQSSA accurately reproduced product formation obtained from full kinetic simulations. With parameters fitted to single- and two-enzyme experiments, it also predicted the observed degradation of substrate by three competing cathepsins. By linking individual enzyme kinetics to competing pathway dynamics, NtQSSA provides a basis for predicting how enzyme abundance alters drug metabolism and designing enzyme mixtures that favor desired biosynthetic products.

## Introduction

When several enzymes act on the same substrate, how much of it passes through each pathway? For a drug cleared by several liver enzymes, the fraction metabolized by each one helps predict how much drug exposure will rise if a second medication inhibits that enzyme [1, 2]. In cell-free synthesis, competing reactions shape the product mix [3]. In one nucleotide synthesis system, changing the timing of enzyme and substrate addition shifted flux between branches and increased the yield of uridine triphosphate 21-fold [4]. In glycan synthesis, the order in which enzymes encounter an intermediate can determine which glycan forms [5]. Controlling the interplay between enzymatic reactions enables the engineering of programmable biochemical networks [6]. In essence, understanding enzyme competition and thereby accurately predicting product formation are central to a wide range of biochemical applications.

The Michaelis–Menten (MM) equation relates the rate of an enzyme-catalyzed reaction to the concentration of free substrate [7, 8]. It can be derived under the standard quasi-steady-state approximation (sQSSA), where the enzyme-substrate complex relaxes rapidly relative to changes in free substrate [9]. This reduction is accurate when substrate sequestration through enzyme binding is negligible [10]. In this regime, the concentration of total unconverted substrate approximates the free concentration available to every enzyme (Fig. 1) [11]. When binding sequesters an appreciable fraction of the substrate, using the total concentration in each rate law counts molecules already bound to a competitor as available.

**Figure 1.**
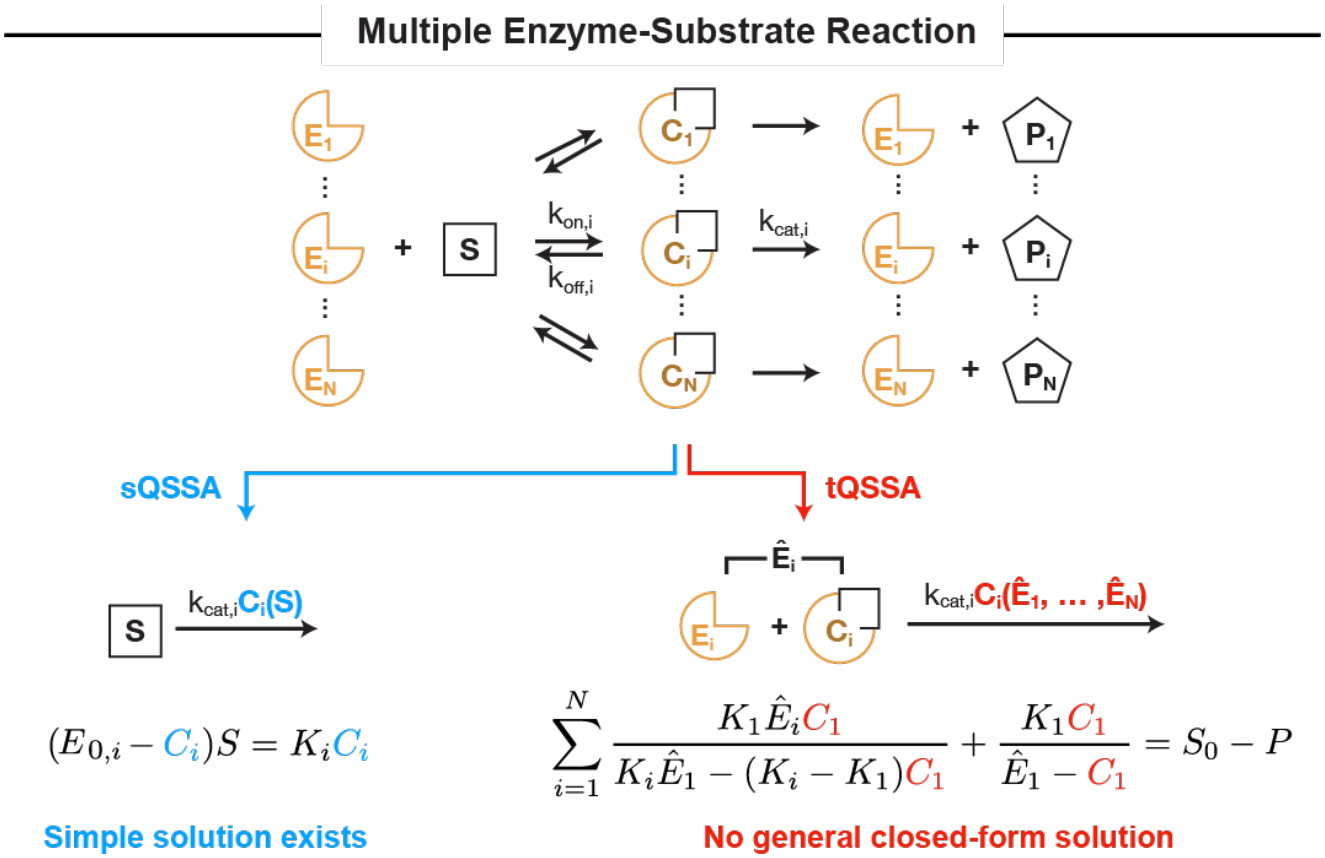
Quasi-steady-state approximations (QSSAs) for a competitive enzyme–substrate reaction network. Multiple enzymes (*E*_*i*_) compete for a common substrate, S, to form enzyme–substrate complexes (*C*_*i*_), which subsequently dissociate into enzymes and their respective products ( *P*_*i*_). The sQSSA yields linear algebraic equations governing the complex concentrations, allowing individual reaction rates to be calculated explicitly (bottom left). In contrast, the tQSSA employs total concentrations as slowly varying variables, resulting in coupled nonlinear algebraic equations for which no general algebraic solution exists for an arbitrary number of competing enzymes (bottom right).

The total quasi-steady-state approximation (tQSSA) accounts for this sequestration by tracking free and bound substrate together as a slowly changing pool [12-15]. This broader validity makes the tQSSA applicable to a wide range of biological systems [14, 16]. For example, the tQSSA accurately captures the dynamics of coupled phosphorylation cycles regulating entry into mitosis [17]. In pharmacokinetic models, it improves predictions of changes in drug exposure following CYP3A4 induction [18] and remains accurate in target-mediated drug disposition when drug and target concentrations are comparable [19]. The tQSSA can also improve kinetic parameter estimation at high enzyme concentrations, where the sQSSA often fails [20].

Competition for a common substrate is one of the simplest ways to couple enzymatic reactions, yet even for this system exact tQSSA formulas are available only in special cases. The amount of substrate bound to one enzyme depends on the amounts bound to the others through substrate conservation. For a single enzyme, the complex concentration can be easily obtained from solving a quadratic equation. In general, however, for *N* enzymes competing for a common substrate, the biologically admissible root of a polynomial of degree at most *N* + 1 must be selected so that all concentrations are nonnegative and satisfy mass conservation. Even for *N* = 2, this selection is nontrivial. In the analogous problem of two drugs competing for one receptor, a real-valued formula selecting the admissible root of the cubic was obtained only recently, 15 years after the reduced model was introduced [21]. For *N* ≥ 4, the polynomial can have degree five or higher, beyond the range of general formulas in radicals.

Numerical solvers can be used to find the physical root, but the choice of solver matters. In the two-drug system, Newton’s method can converge to a root outside the concentration bounds [21]. While bisection within those bounds reliably selects the biologically admissible root [22], the search must be repeated at every rate evaluation. This computational cost becomes particularly burdensome in applications requiring repeated simulations, such as parameter estimation [23, 24]. Explicit alternatives include a first-order approximation for consumer-substrate networks [25] and a linearization for competing substrates [26]. The latter drops second- and higher-order terms in complex concentrations and can lose accuracy when a substantial fraction of the substrate is bound. Therefore, the challenge is to retain the broader concentration range of the tQSSA in an explicit rate law for any number of competing enzymes.

Here we derive NtQSSA, a closed-form approximation to the tQSSA for any number of enzymes competing for one substrate. Through geometric analysis and minimax optimization, we reduce the coupled system to a single quadratic equation. Minimizing the worst-case linearization error for each relation between complex concentrations gives an explicit bound on the error in the coupled solution. In benchmarks with up to 20 competing enzymes, evaluating NtQSSA was 1.5 to 49 times faster than the numerical root-finding methods tested. In metabolic models parameterized for 14 drugs, NtQSSA gave the closest agreement with full mass-action simulations of total product formation at every initial drug concentration tested. Finally, using published experimental data from a proteolytic reaction network [27], we estimated kinetic parameters from single- and two-enzyme reactions. Without further fitting, NtQSSA yielded the lowest prediction error among the tested approximations for both elastin and gelatin degradation in the three-enzyme mixture. By accounting for how much substrate each enzyme binds, NtQSSA makes it possible to use kinetics measured in simpler mixtures to predict product formation when competing pathways act together.

## Results

### QSSAs for ODEs describing the multiple enzyme-substrate interactions

Enzyme–substrate reactions involving *N* competing enzymes can be described by the following system of ordinary differential equations (ODEs) based on mass-action kinetics:

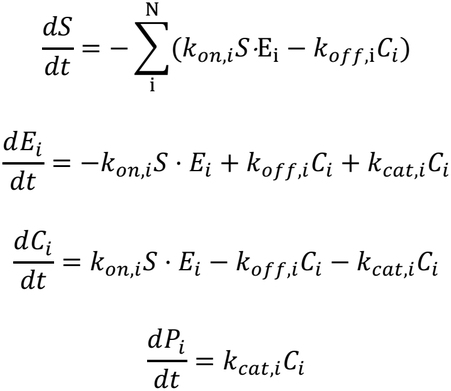

where *S, E*_*i*_ and *C*_*i*_ respectively denote the concentrations of the substrate, *i* th enzyme and its enzyme–substrate complex. We refer to this system as the full kinetic model. Note that the initial enzyme concentrations, *E*_0,*i*_ ≡ *E*_*i*_ + *C*_*i*_, and the initial substrate concentration, 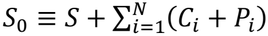, are conserved. The sQSSA can be obtained by solving *dC*_*i*_/*dt* = 0:

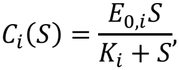

where 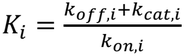 is the MM constant of *i*th enzyme.

Introducing the total (unconverted) substrate concentration, 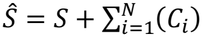, the full kinetic model can be reformulated as follows:

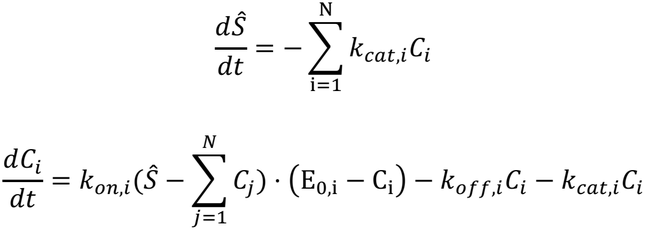

where the total product concentration 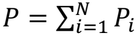 can be recovered from 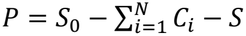. Assuming that the complex *C*_*i*_ reaches a quasi-steady state (QSS) more rapidly than *Ŝ*, tQSSA is obtained by solving *dC*_*i*_/*dt* = 0. However, solving the resulting algebraic system is equivalent to solving a polynomial equation of degree *N* + 1, which does not readily admit a closed-form solution for general *N*.

### Overview of NtQSSA, a precise QSSA approximation for multiple enzyme-substrate interactions

Instead, we derive a precise approximation of tQSSA, the NtQSSA, based on geometric analysis and minimax optimization (see Methods for detailed derivation). The *N* + 1th-order equation arising from tQSSA can be represented as a system of equations consisting of total substrate conservation and the *N* relations between complex concentrations. We interpret this system of equations geometrically in ℝ^*N* + 1^. The relations between complexes correspond to a curve parametrized by *C*_1_ (Fig. 2a, blue curve; *ℐ*_1_), the complex with the smallest Michaelis constant ( *K*_1_), and the substrate conservation law is equivalent to a plane (Fig. 2a, green plane; *ℐ*_2_). The solution of tQSSA therefore is located at the intersection of curve *ℐ*_1_ and plane *ℐ*_2_ (Fig. 2a, red star).

**Figure 2.**
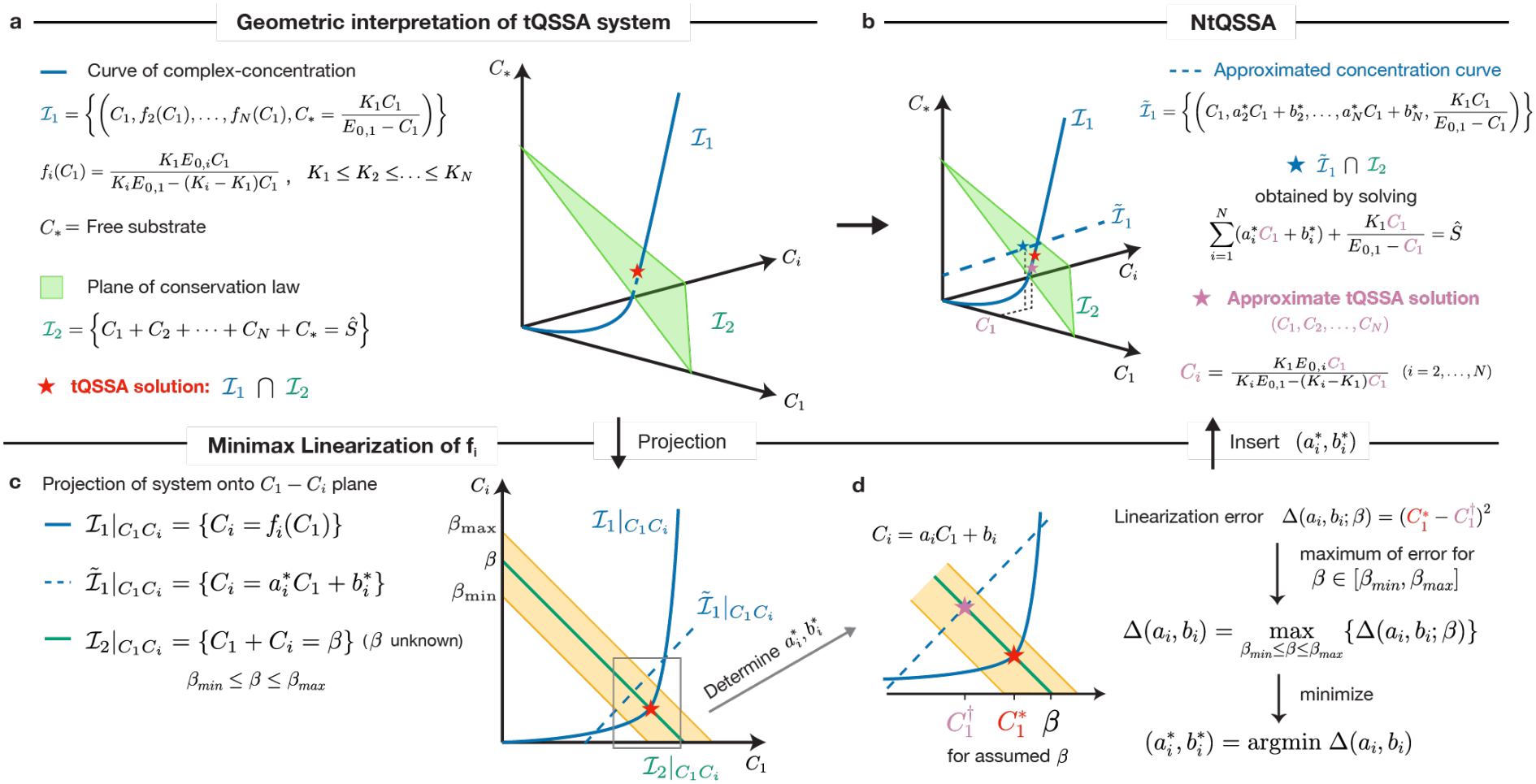
Overview of NtQSSA, a precise QSSA approximation for multiple enzyme-substrate interactions. **(a)** Geometric interpretation of the tQSSA system. The tQSSA equations define a complex-concentration curve (blue) and a conservation plane (green) in the space of enzyme–substrate complex concentrations. The complex-concentration curve (ℐ_1_) is parameterized by *C*_1_, the complex associated with the smallest Michaelis constant (*K*_1_ ≤ *K*_2_≤⋯≤ *K*_*N*_). The conservation plane (ℐ_2_) represents conservation of total substrate, with *C*_*_ denoting the free-substrate concentration. The exact tQSSA solution corresponds to the intersection of ℐ_1_ and ℐ_2_ (red star). **(b)** NtQSSA introduces a linear curve (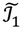; blue dashed line) whose intersection (blue star) with the conservation plane approximates the *C*_1_ value of the exact tQSSA solution (red star). This linearization reduces the coupled tQSSA system to a single quadratic equation for *C*_1_, enabling a closed-form solution. Plugging the approximated *C*_1_ into the relation with other *C*_*i*_ (right, bottom equation) provides an approximation for the entire complex concentrations (pink star). **(c)** Minimax linearization of the complex-concentration functions. ℐ_1_ is projected onto the (*C*_1_ – *C*_*i*_) plane (blue solid line). The projected complex-concentration function is approximated by the linear function (*C*_*i*_ = *a*_*i*_*C*_1_ + *b*_*i*_; blue dashed line). The slice of the conservation plane ℐ_2_ (*C*_1_ + *C*_*i*_ = β; green solid line) is constructed, by setting *β* to the sum of the true *C*_1_ and *C*_*i*_ values, so that its intersection with the projection of ℐ_1_ is the projected intersection of ℐ_1_ and ℐ_2_. *β* depends on the unknown exact tQSSA solution and therefore cannot be determined a priori. Instead, bounds (β_*min*_ ≤ β ≤ β_*max*_) are derived (see Methods). **(d)** Determination of the optimal linearization by minimax optimization. For each possible *β*, the linearization error (Δ(*a*_*i*_, *b*_*i*_; β); right, top) is defined as the squared difference between the exact tQSSA solution (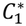; red star) and its linearized approximation (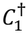; pink star). Across the admissible range of β ∈ [*β*_*min*_, *β*_*max*_], the maximum error Δ(*a*_*i*_, *b*_*i*_) is then determined (right, middle). Then the optimal coefficients 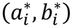 are chosen to minimize this maximum error (right, bottom). Substitution of these optimal coefficients into the expression in **(b)** yields the closed-form NtQSSA approximation.

In general, finding a closed-form formula for this intersection is unattainable. Instead, we introduce a linear curve *C*_*i*_ = *a*_*i*_*C*_1_ + *b*_*i*_ (Fig. 2b; blue dashed line; 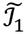), to derive a closed-form approximation of tQSSA. The intersection of 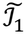. and the conservation law plane *ℐ*_2_ (Fig. 2b; blue star) can then be easily determined by solving the quadratic equation (Fig. 2b, right middle). Substituting the resulting *C*_1_ coordinate into the *N* complex-concentration relations (Fig. 2b, right bottom) yields closed-form approximations for all the complex concentrations (Fig. 2b; pink star). The linearization coefficients *a*_*i*_ and *b*_*i*_ are determined to make the approximate solution as close as possible to the exact solution.

In detail, the coefficients are derived by minimizing the maximum possible linearization error separately for each complex-concentration relation. For this, we consider the projection of *ℐ*_1_ and 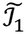. onto the (*C*_1_ − *C*_*i*_) plane (Fig. 2c; blue solid curve 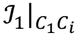 and blue dashed line 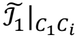, respectively) and the slice of *ℐ*_2_ (*C*_1_ + *C*_*i*_ = *β*; Fig. 2c; green solid line 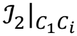). Then its intersection with 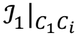 becomes the projection of the intersection of *ℐ*_1_ and *ℐ*_2_ onto the (*C*_1_ − *C*_*i*_) plane. However, we cannot pinpoint the value of *β*, the sum of the true *C*_1_ and *C*_*i*_ values, until we solve tQSSA exactly. Instead, we derive the admissible range of *β* (*β*_min_ ≤ *β* ≤ *β*_max_; see Methods for detailed derivation) a priori by exploiting the convexity of 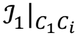 (Fig. 2c).

To determine the optimal *a*_*i*_ and *b*_*i*_, we define the linearization error Δ(*a*_*i*_, *b*_*i*_; *β*) given *β* as the squared difference between the true solution 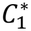 (Fig. 2d; red star) and the intersection 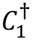 (Fig. 2d; pink star) of 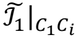 and *C*_1_ + *C*_*i*_ = *β* (Fig. 2d; top right equation). As Δ(*a*_*i*_, *b*_*i*_; *β*) depends on *β*, we derived the possible maximum error Δ(*a*_*i*_, *b*_*i*_), the maximum of Δ(*a*_*i*_, *b*_*i*_; *β*) over *β*_min_ ≤ *β* ≤ *β*_max_ (Fig. 2d, right middle; see Methods). Finally, we obtained the closed-form expression for its minimizer 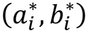 (Fig. 2d, right bottom; see Methods):

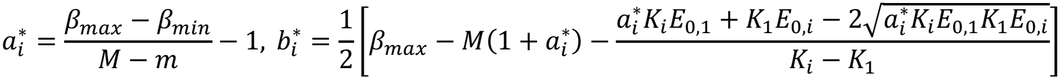

where *m* and *M* are constants determined by *Ŝ* (see Methods). Note that 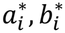 can be continuously extended for *K*_*i*_ → *K*_1_ so that 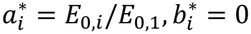 when *K*_*i*_ = *K*_1_.

With these optimized coefficients, the approximate solution of *C*_1_ is determined as a root of the quadratic equation (Fig. 2b, right middle),

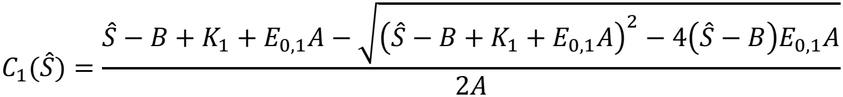

where 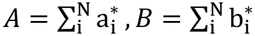 and 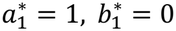. Accordingly, *C*_*i*_’s are determined by plugging in the above *C*_1_ to *C*_1_ − *C*_*i*_ relation (Fig. 2b, right bottom). These constitute NtQSSA, a closed-form approximation for the nonlinear tQSSA equation. Although these coefficients minimize the error only for each individual relation, the error of the resulting coupled solution is bounded by a weighted sum of these individual minimax errors (see Supplementary Material).

We evaluated the accuracy and computational speed of NtQSSA in approximating tQSSA for systems involving multiple enzymes (*N* ∈ [2,3,5,10,20]) through numerical simulations. For each *N*, we generated 10,000 random parameter sets and compared the complex concentrations obtained from NtQSSA with the numerically obtained exact tQSSA solutions 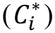, yielding median relative errors ranging from 1.2 × 10^−9^ to 3.9 × 10^−5^. These errors were four to eight orders of magnitude smaller than those obtained using conventional QSSA methods (sQSSA, summed tQSSA, Besya-Rao. See Methods for details; Fig. S1). Moreover, NtQSSA was 1.5- to 49-fold faster than numerical root-finding methods (Newton, Brent, Bisection, and fsolve. See Methods for details; Fig. S2). Notably, while the accuracy and convergence speed of numerical methods can depend on initial estimates (Fig. S2), NtQSSA eliminates this dependence.

### NtQSSA accurately approximates multiple enzyme-substrate systems across different pathway-contribution regimes

We evaluate the accuracy of NtQSSA for approximating enzyme-substrate reactions with three enzymes, as well as conventional QSSA methods. As the Besya-Rao approximation was originally proposed for multi-substrate reactions, we derived its variation for multi-enzyme reactions (see Methods). We compared each method over different combinations of relative pathway contribution, initial enzyme concentration *E*_0_ (equal for every enzyme), and substrate concentration *S*_0_. The relative pathway contribution is parameterized by a nominal pathway-contribution ratio *c*, and the Michaelis constants are accordingly set by *K*_1_: *K*_2_: *K*_3_ = 1: 1/*c*: 1/*c*^2^. Here, *k*_cat_ and ∑ 1/*K*_*i*_ (Fig. 3a, top) are fixed so that the typical scale of reaction rate (*k*_cat_ × ∑ 1/*K*_*i*_) remains unchanged. For each combination, the corresponding system is simulated with the QSSA methods and with the full kinetic model until 99% of the substrate is converted to product (*t*_end_; Fig. 3a, middle). Then, we define and evaluate AUC error by the area of the absolute difference between the product production curve *P*_approx_ from QSSA and *P*_full_ from the full model, normalized by *S*_0_ ⋅ *t*_end_ (Fig. 3a, bottom).

**Figure 3.**
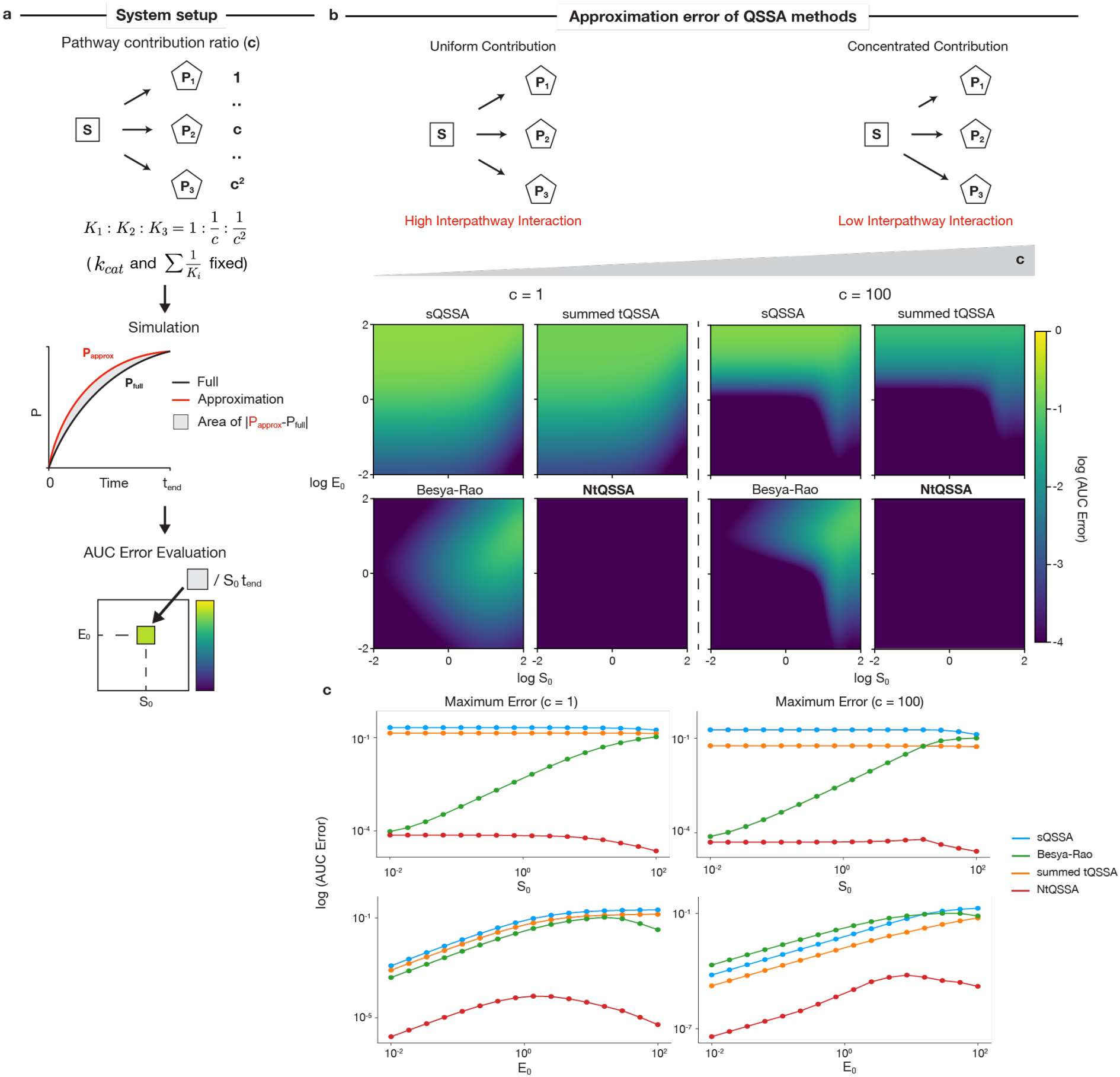
NtQSSA accurately approximates multiple enzyme–substrate systems across different pathway-contribution regimes. **(a)** We consider a system consisting of three enzymes competing for a single substrate. The Michaelis constants were set to *K*_1_: *K*_2_: *K*_3_ = 1: 1/*c*: 1/*c*^2^, with identical *k*_cat_ across pathways and fixed ∑ 1/*K*_*i*_ (top). We simulated the system using either the full reaction equations or different QSSA methods and compared the area under the product-production curve (middle). This analysis was repeated across a range of initial enzyme and substrate concentrations, and the absolute difference between the approximate and full product trajectories normalized by *S*_0_ ⋅ *t*_*end*_ was evaluated (AUC error; bottom). *t*_*end*_ was defined as the time at which 99% of initial substrate was converted to product in the full model. **(b)** We tested two conditions where each pathway contributes equally (*c* = 1; top, left) or one pathway dominates (*c* = 100; top, right). In both cases, NtQSSA outperforms other QSSA methods across *E*_0_ and *S*_0_ ranges (bottom panels). NtQSSA remains relatively accurate (AUC error < 10^−9^) even under equal contribution condition (bottom, left), while other methods become increasingly inaccurate especially under higher *E*_0_. **(c)** Maximum approximation errors for each *S*_0_, obtained by maximizing over *E*_0_ (top), and for each *E*_0_, obtained by maximizing over *S*_0_ (bottom), are shown for *c* = 1 (left) and *c* = 100 (right).

We consider two cases for relative pathway contribution: uniform across all pathways (*c* = 1) and concentrated at a specific pathway (*c* = 100; Fig. 3b, top). For each case, AUC error is evaluated across a range of *E*_0_ and *S*_0_ (both 0.01µM to 100µM; Fig. 3b, bottom). In both cases, NtQSSA outperforms other QSSA methods across the entire parameter range. Especially, while other methods exhibit greater error in the uniform contribution case (*c* = 1; Fig. 3b, left), NtQSSA remains precise with error less than 10^−4^. These tendencies remain the same even in enzyme-substrate reactions with *N* ∈ [5,10,20] enzymes (Fig. S3). The maximum error for each *S*_0_ (Fig. 3c, top) and *E*_0_ (Fig. 3c, bottom), obtained by maximizing over *E*_0_ and *S*_0_ respectively, is also plotted. While Besya-Rao becomes inaccurate as *S*_0_ increases, the error of NtQSSA instead decreases (Fig. 3c, top left) or remains relatively low (Fig. 3c, top right). Even when *E*_0_ increases, the error of other methods increases, whereas that of NtQSSA peaks and then declines (Fig. 3c, bottom left) or remains relatively low (Fig. 3c, bottom right). These results show that NtQSSA can accurately describe multi-enzyme-substrate reactions across a broader range of enzyme and substrate concentrations, even under uniform pathway conditions where other QSSA methods often become inaccurate.

### NtQSSA accurately approximates multi-enzyme drug metabolism dynamics

Having confirmed the accuracy of NtQSSA, we next investigated its applicability to biologically relevant systems. Drug metabolism provides a representative example of an enzyme–substrate reaction system, as many drugs are metabolized by multiple enzymes. Such processes can be modeled as multiple enzyme–substrate reactions (Fig. 4a), in which the contribution of each metabolic pathway depends on enzyme abundance and kinetic parameters.

**Figure 4.**
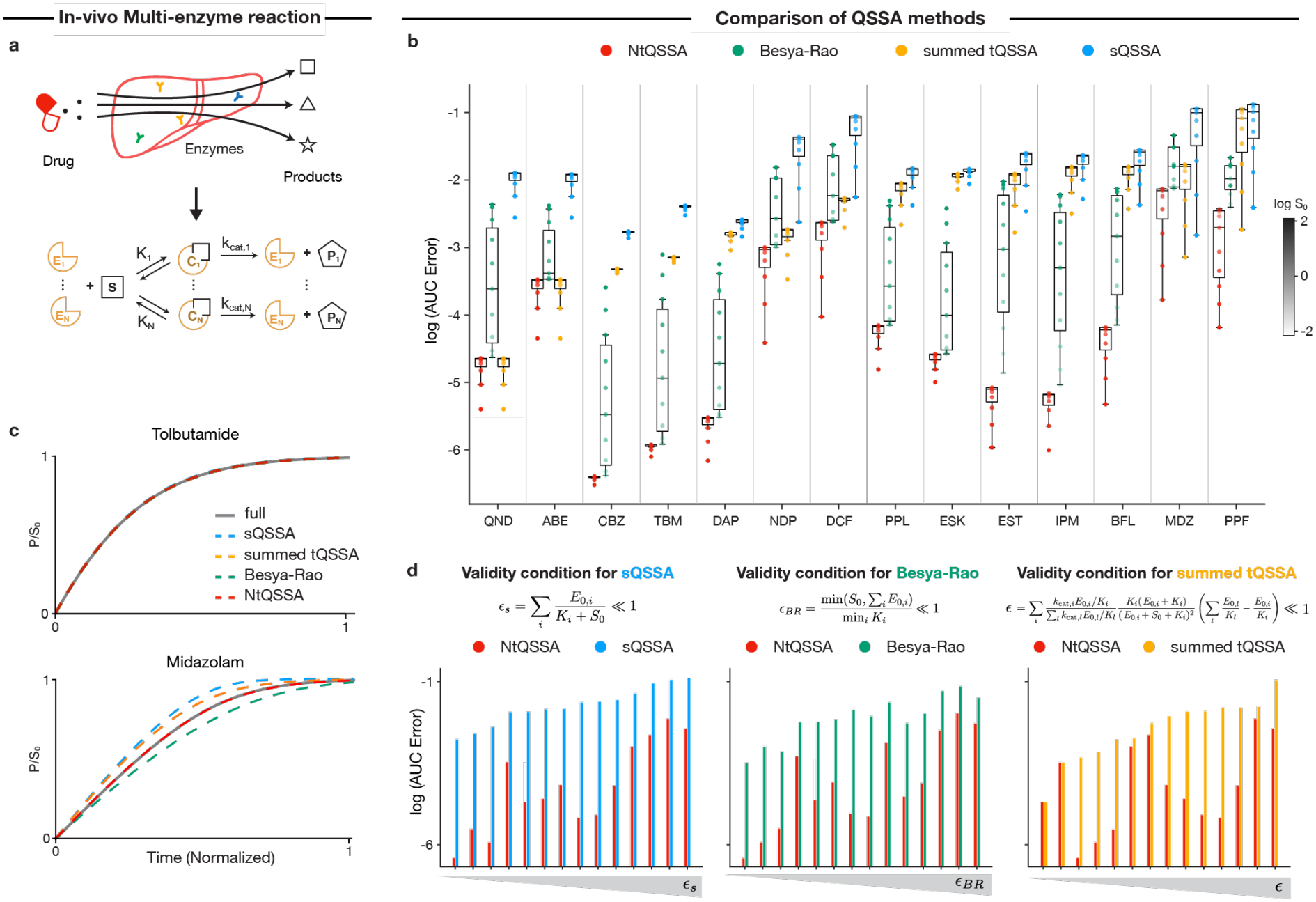
NtQSSA accurately approximates multi-enzyme drug metabolism dynamics. **(a)** A drug can be metabolized by multiple enzymes in vivo, giving rise to a multi-enzyme–substrate system. **(b, c)** We simulated this system using the full kinetic model and QSSA methods, with kinetic parameters (*K*_*M*_, *k*_*cat*_; Tab. S1) derived from fourteen drugs metabolized through multiple enzymes. *E*_0_ were set to in vivo hepatic concentrations (Tab. S1) of each enzyme, while *S*_0_ were varied across a physiologically realistic range (*S*_0_ ∈ [10^−2^, 10^2^]µM). For the full model, *k*_*on*_ = 100*µM*^−1^*min*^−1^ is used. **(b)** AUC errors of each QSSA method are shown across different drugs and *S*_0_, with transparent markers indicating lower *S*_0_. NtQSSA (red) consistently remains the most precise among all QSSA methods. Although the method of Besya-Rao outperformed sQSSA and summed tQSSA for most drugs at low initial drug concentrations, its accuracy deteriorates substantially at high *S*_0_. **(c)** Representative simulation results are shown for *S*_0_ = 10*µM* for two drugs. All QSSA methods accurately track the product-production curve for Tolbutamide (upper), whereas only NtQSSA precisely tracks the full dynamics of Midazolam metabolism (lower). **(d)** We further ranked drugs according to their respective validity coefficients *ϵ*_*s*_ (sQSSA; left), *ϵ*_*BR*_ (Besya-Rao; middle), and *ϵ*(summed tQSSA; right; see Methods for derivation). Lower validity coefficients indicate conditions under which the corresponding QSSA is expected to be accurate. For each drug, both the validity coefficient and the AUC error are taken as their maximum over *S*_0_ ∈ [10^−2^, 10^2^]µM. The AUC errors of each drug are shown as bar charts.

We collected kinetic parameters for 14 drugs metabolized by multiple enzymes (Tab. S1), along with the corresponding in vivo hepatic enzyme concentrations. Using these parameters, we simulated drug metabolism with the full kinetic model and four QSSA methods over a physiologically relevant range of initial drug concentrations (*S*_0_: 10^−2^µ*M* to 10^2^µ*M*). For the full kinetic model, the association rate constant, *k*_*on*_, was uniformly set to 100*µM*^−1^*min*^−1^ for all pathways, while other values are also examined (Fig. S4). We then quantified the AUC error (as defined in Fig. 3a) of each QSSA method relative to the full kinetic model.

NtQSSA consistently yielded the lowest AUC error across all 14 drugs and the entire range of initial drug concentrations (Fig. 4b). In contrast, the accuracy of the other QSSA methods varied substantially with drug identity and initial concentration. For example, although Besya-Rao outperformed sQSSA and summed tQSSA for most drugs at low initial drug concentrations, its error increased sharply at higher concentrations. For quinidine (QND) and abemaciclib (ABE), it was even less accurate than summed tQSSA at every concentration. These results demonstrate that, whereas conventional QSSA methods exhibit substantial sensitivity to drug-specific kinetic regimes and substrate concentrations, NtQSSA provides a consistently accurate approximation of drug metabolism dynamics across diverse physiological conditions.

To further illustrate these differences, we examined the time-course dynamics of two representative drugs, tolbutamide and midazolam, which exhibit distinct approximation regimes: every QSSA method yielded a 7.8- to 2.3 × 10^3^-fold larger AUC error for midazolam than for tolbutamide at *S*_0_ = 10µ*M*. We compared the product formation curves predicted by each QSSA method with those of the full kinetic model (Fig. 4c). For tolbutamide, all QSSA methods closely reproduced the full-model trajectory. For midazolam, however, all methods except NtQSSA exhibited substantial deviations from the full-model trajectory.

To understand the origin of this drug-dependent accuracy, we examined the validity conditions underlying each conventional QSSA method. First, the error of sQSSA increased as the validity coefficient *ϵ*_*S*_, defined by the sum of *E*_0,*i*_ divided by *S*_0_ + *K*_*i*_, became greater (Fig. 4d, left). Next, the Besya-Rao’s method relies on the assumption that enzyme and substrate concentrations are sufficiently small relative to the MM constant, therefore its error increased with *ϵ*_*BR*_ (Fig. 4d, middle). Finally, summed tQSSA independently applies the single-enzyme tQSSA to each metabolic pathway and sums the resulting approximations, thereby neglecting interactions between competing pathways. To quantify these neglected effects, we derived an interpathway interaction coefficient ( *ϵ* ; see Methods for derivation). This coefficient incorporates both the relative contributions of individual pathways and their interactions, therefore increases when multiple pathways contribute substantially to drug metabolism. Consistent with this prediction, the AUC error of summed tQSSA increased across drugs ordered by their interpathway interaction coefficients (Fig. 4d, right). Together, these demonstrate that the validity conditions of conventional methods could indeed be violated under realistic kinetic parameter and concentration regimes.

### NtQSSA can be integrated into a complex reaction network to accurately predict reaction dynamics

In biochemical systems, enzyme–substrate reactions are often embedded in complex reaction networks rather than occurring as isolated N:1 interactions. Within such networks, enzyme and substrate concentrations, as well as kinetic parameters, can span a wide range, necessitating QSSA methods that remain accurate across diverse reaction conditions. To investigate the applicability of NtQSSA to such networks, we considered a proteolytic reaction network [27] in which multiple cathepsins (Cat K, S, and L) degrade extracellular matrix proteins, elastin and gelatin (Fig. 5a). In this network, cathepsins undergo spontaneous inactivation and also act as substrates for other cathepsins, thereby forming a network of interconnected proteolytic reactions, including autodigestion (see Methods for detailed network description).

**Figure 5.**
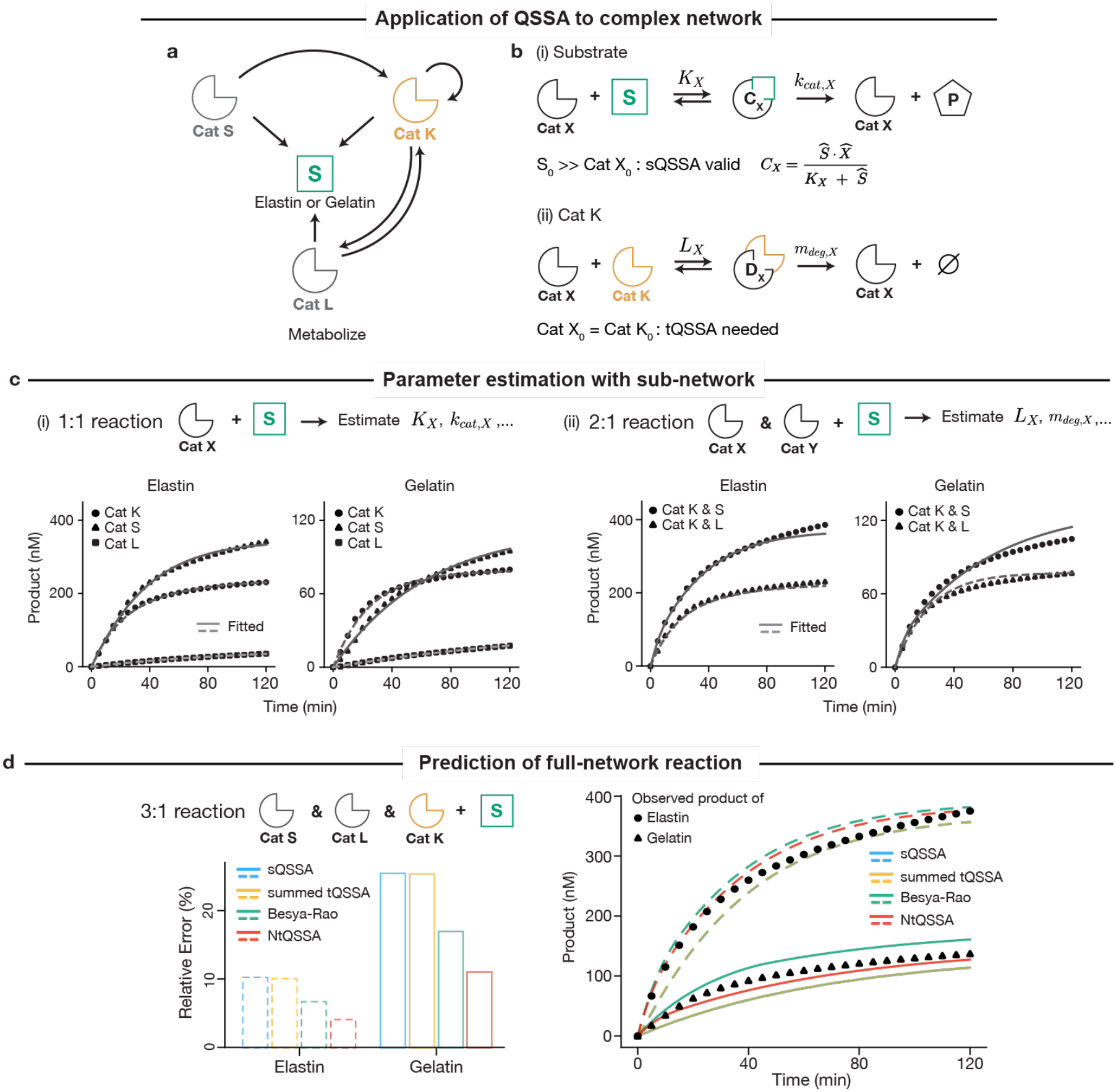
NtQSSA can be integrated into a complex reaction network to accurately predict reaction dynamics. **(a)** Schematic of the proteolytic reaction network (see Methods for the full reaction dynamics). Two substrates, elastin and gelatin, can be degraded by three cathepsins (cat K, S, and L), which can themselves undergo degradation by other cathepsins or through autodigestion. **(b)** QSSA is applied to this reaction network. (i) Because the *S*_0_ (714 nM for elastin and 1,282 nM for gelatin) are substantially higher than the concentration of the cathepsins (33 nM each), sQSSA is applied to substrate degradation reactions. (ii) In contrast, the comparable concentrations of the cathepsins limit the validity of sQSSA, motivating the use of tQSSA for reactions involving Cat K as a substrate. **(c)** Reaction parameters are estimated (Michaelis constants, catalytic rate constants, and remaining kinetic parameters) using experimental data from subnetworks. Parameters are estimated using exact tQSSA solutions, which are tractable for these subnetworks. (i) Each substrate is degraded by individual cathepsins. (ii) Each substrate is degraded by pairs of cathepsins. Fitted trajectories (gray lines) are plotted against experimental observations. **(d)** Using the estimated parameters, substrate degradation in the full network is predicted by applying different QSSA methods to reactions involving Cat K as a substrate. The bars show the prediction error for each substrate and approximation (left). Predicted product concentration trajectories (dashed lines for elastin and solid lines for gelatin) are plotted against experimental observations for elastin (circle) and gelatin (triangle). NtQSSA achieves the lowest prediction error for both substrates, whereas Besya–Rao tends to overestimate product formation and both sQSSA and summed tQSSA tend to underestimate it.

We applied QSSA to two distinct parts of this reaction network. First, for reactions involving the degradation of elastin or gelatin (Fig. 5b(i)), the initial substrate concentrations (714 nM and 1,282 nM, respectively) are substantially higher than those of individual cathepsins (33 nM). Thus, sQSSA can be employed to approximate the concentrations of the corresponding Cat X-substrate complexes (X=K, S, or L; Fig. 5b(i), bottom). In contrast, for reactions in which Cat K is degraded by other cathepsins or by itself (Fig. 5b(ii)), the initial concentrations are identical. Under such conditions, sQSSA could become inaccurate, motivating the use of tQSSA.

To predict the reaction dynamics of the full network, we first estimated kinetic parameters using experimental data from its subnetworks (Fig. 5c). Since exact tQSSA solutions are tractable for these simpler subnetworks, we employed them for parameter estimation. Specifically, using data from reactions involving a single cathepsin and a single substrate (1:1 reactions), we estimated the *K*_*X*_, *k*_cat,*X*_, and spontaneous inactivation rates of the cathepsins (Fig. 5c(i)). Subsequently, using data from reactions involving two cathepsins and a single substrate (2:1 reactions), we estimated the parameters governing interactions between cathepsins, including the *L*_*X*_ and *m*_deg,*X*_ (Fig. 5c(ii)).

Using the estimated parameters, we predicted the reaction dynamics of the full network, in which all three cathepsins simultaneously degrade each substrate (3:1 reactions; Fig. 5d). We compared four QSSA methods applied to reactions involving the degradation of cat K, while keeping the remaining reaction dynamics identical. NtQSSA yielded the lowest relative prediction error for both substrates, followed by Besya–Rao, summed tQSSA, and sQSSA (Fig. 5d, left). The predicted product concentration trajectories showed that the Besya–Rao overestimated product formation for both substrates, whereas summed tQSSA and sQSSA underestimated it (Fig. 5d, right). These results demonstrate the importance of accurate QSSA methods such as NtQSSA in predicting the dynamics of complex biological reaction networks, where approximation errors in individual reactions can propagate through interconnected reactions and compromise the predictive accuracy of the overall network.

## Discussion

In this study, we developed NtQSSA, a closed-form approximation to the tQSSA for an arbitrary number of competing enzymes, by exploiting the geometric structure of the underlying nonlinear system and employing minimax optimization. Through numerical simulations, we demonstrated that NtQSSA maintains high accuracy across a broad range of kinetic parameters and reaction conditions. In metabolic models parameterized for 14 drugs, NtQSSA reproduced total product formation in the full kinetic model more accurately than the other QSSA methods tested. Finally, by applying NtQSSA to a proteolytic reaction network, we demonstrated that the choice of QSSA for reactions involving cathepsin K can substantially influence the predictive accuracy of the entire reaction network. With the same parameters fitted to single- and two-enzyme experiments, the model incorporating NtQSSA best predicted both elastin and gelatin degradation in the three-enzyme mixture without further fitting.

How a shared substrate is allocated among competing enzymes has been a longstanding question in biochemistry [28, 29]. The cathepsin experiments show how that competition can affect products measured elsewhere in a network (Fig. 5). All four approximations used the same parameters, and the only difference was how they calculated the complexes’ concentration involved in cat K degradation. With all three enzymes present, the model incorporating NtQSSA gave the lowest prediction error for both elastin and gelatin. In a broader sense, accurately accounting for such competition becomes particularly important when individual enzyme–substrate reactions are integrated into larger biological systems [17, 30].

The same principle may extend to larger-scale biological systems, such as in vivo drug metabolism [18, 31]. Earlier studies found that the tQSSA improved predictions of hepatic clearance for drugs with low MM constants [32] and of changes in drug exposure following CYP3A4 induction [18]. More recently, the tQSSA has been incorporated into bottom-up physiologically based pharmacokinetic (PBPK) models, in which the rates of competing metabolic pathways are calculated independently and subsequently summed (i.e. summed tQSSA) [33]. In our simulations of 14 drugs, neglecting competition among metabolic pathways introduced errors in total product formation relative to the full kinetic model, particularly when multiple pathways made comparable contributions (Fig. 4). Incorporating NtQSSA into existing PBPK models may further improve predictions of drug clearance and drug-drug interactions. Future studies combining selective enzyme inhibition experiments in human hepatocytes [34, 35] or emerging liver-on-a-chip platforms [36, 37] with clinical pharmacokinetic data could evaluate whether more accurate descriptions of competing metabolic pathways translate into improved predictions of systemic drug exposure.

QSSAs are also relevant to the inverse problem of parameter inference of reaction networks. Full kinetic models can be difficult to identify from limited observations due to poor identifiability or risk of convergence to local minima [38, 39]. QSSAs have therefore been employed to reduce the number of parameters to be estimated [40, 41]. However, sQSSA can yield biased kinetic parameter estimates even when it closely reproduces observations [14]. Such bias may lead to incorrect interpretations of individual reaction kinetics and the functional roles of network components. Thus, the accuracy of QSSA is also important for understanding their underlying mechanisms. Future studies could investigate whether the improved approximation accuracy of NtQSSA translates into more accurate parameter estimates in networks involving competing enzyme-substrate reactions.

Previous attempts to approximate the tQSSA for competing enzyme-substrate reactions have relied on the neglect of higher-order terms or linearization around a specific point [25, 26]. In contrast, NtQSSA employs minimax optimization to minimize the maximum linearization error over a bounded domain determined by the geometry of the nonlinear relations between complex concentrations. This mathematical approach may be applicable to a broader class of biochemical reaction networks, in which nonlinear rate laws such as MM kinetics, power laws, and Hill functions are widely used [42-44]. By exploiting conservation laws, stoichiometric constraints [45], and geometric properties of nonlinear functions (e.g. monotonicity and convexity), one may identify admissible domains over which minimax linearization can be performed. Beyond reducing the computational burden, such linearization could facilitate analytical investigations of steady states and transient dynamics in complex nonlinear reaction networks [46-48]. Thus, the mathematical framework underlying NtQSSA may serve as a foundation for the analytical study of biochemical reaction networks, not merely as an alternative to numerical solvers.

A closed-form rate law may also be useful when each simulation requires many rate evaluations. Stochastic and spatially resolved models provide examples [16, 49-51] where repeated evaluations can be computationally demanding [52]. In deterministic simulations, an explicit expression removes the need to set tolerances for an inner root solver when evaluating rates or approximating their derivatives [53, 54]. However, the validity of NtQSSA in these modeling frameworks requires further investigation. For example, when *N* = 1, the quadratic tQSSA accurately captured enzyme kinetics in deterministic reaction–diffusion models when diffusion was sufficiently slow [49]. In spatial stochastic models of gene regulation, however, the same approximation can become inaccurate under tight binding and comparable numbers of transcription factors and DNA binding sites [55]. Thus, future studies should investigate whether the computational advantages of NtQSSA translate into improved simulation efficiency without compromising accuracy in stochastic and spatially resolved models.

Several limitations should be acknowledged. First, the current formulation of NtQSSA is restricted to enzymes with a single substrate-binding site. Extending the framework to more complex reaction mechanisms, such as multisite binding, cooperative binding, and reactions involving multiple substrates [56], would broaden its applicability. Second, the proteolytic reaction network examined in this study (Fig. 5) was based on a previously proposed network structure, which may not represent the true underlying interactions. Third, as NtQSSA is designed to accurately approximate the tQSSA, its validity fundamentally depends on that of the underlying tQSSA. Thus, even when NtQSSA closely approximates the exact tQSSA solution, deviations from the full kinetic dynamics may persist when the timescale separation required by the tQSSA is insufficient [15, 57]. Finally, although NtQSSA provides a closed-form rate law, the complexity of its mathematical expression may limit its utility, particularly compared with simpler rate laws such as the conventional MM equation. Further simplification of NtQSSA under specific kinetic regimes would be a valuable direction for future research.

In summary, NtQSSA provides a mathematical framework for bridging individually characterized reaction kinetics and the collective dynamics of biochemical systems, with potential applications in both predictive modeling and mechanistic inference.

## Methods

### Brief introduction to derivation of NtQSSA

Here we summarize the derivation of NtQSSA. Detailed derivation can be found in Supplementary Materials.

#### Geometric simplification of the tQSSA equation system

To obtain tQSSA for enzyme-substrate reactions with *N* enzymes, we should solve the following system of equations

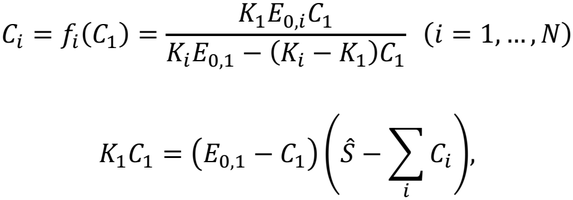

which is equivalent to a *N* + 1th-order algebraic equation about *C*_1_. Because this system of equations has arbitrary coefficients, by the Abel-Ruffini Theorem, we cannot find its solution in radicals for *N* ≥ 4.

To interpret this system geometrically, we introduce the free substrate *C*_*_ = *Ŝ* − ∑_*i*_ *C*_*i*_ as a new variable. Then, the system can be rewritten as follows:

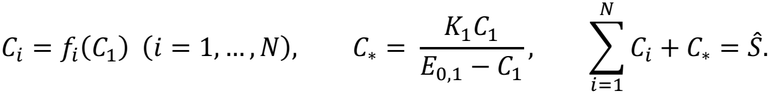

Therefore, the solution can be represented as an intersection of a curve of complex concentration ℐ_1_ and a plane of conservation law ℐ_2_ in *N* + 1 dimension defined by

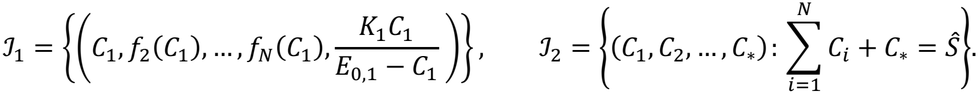

We can prove that there is a unique biologically meaningful intersection (i.e., 0 ≤ *C*_*i*_ < *E*_0,*i*_ for all *i*; see Supplementary Material). As mentioned earlier, it is impossible to find a closed-form solution for the intersection between ℐ_1_ and ℐ_2_. So, we construct a simplified linear curve

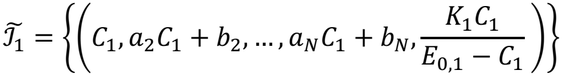

by linearizing 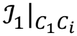 for each *i* and find the *C*_1_ -coordinate of the intersection of 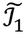 and ℐ_2_ by solving a quadratic equation

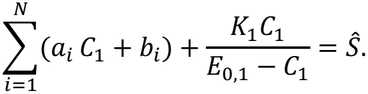

This allows us, after determining suitable linearization coefficients 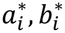 to find a closed formula for complex concentrations:

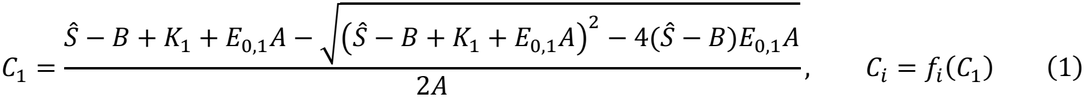

where 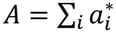 and 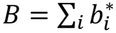.

#### Derivation of admissible range of *β*

The projection of the intersection between ℐ_1_ and ℐ_2_ onto the (*C*_1_ − *C*_*i*_) plane is the intersection of the projection 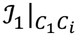 (*C*_*i*_ = *f*_*i*_(*C*_1_)) and the slice 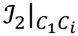 (*C*_1_ + *C*_*i*_ = *β*), which is obtained by fixing all the other coordinates of ℐ_2_ at their values at the intersection; hence, *β* is the sum of the *C*_1_ and *C*_*i*_ coordinates of the intersection between ℐ_1_ and ℐ_2_. However, we cannot determine *β* until we solve tQSSA exactly. Thus, we cannot construct 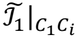 to match 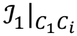 at the intersection. Instead, we find the admissible range of *β*.

An important fact for setting up *β*_min_ and *β*_max_ is that *f*_*i*_ is increasing and convex over the biologically meaningful region [0, *E*_0,1_) (see Supplementary Material for the proof). From this fact, we can say that 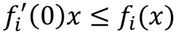 for all *x* ∈ [0, *E*_0,1_), implying

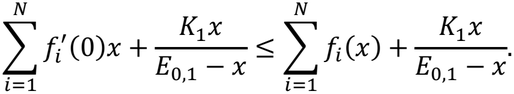

Note that the right hand side becomes *Ŝ* when *x* is the *C*_1_ coordinate of the intersection between 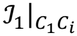 and 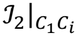. Because each side increases as *x* increases, the root *γ* of

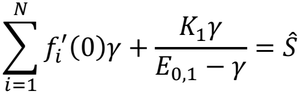

becomes an upper bound of the *C*_1_ coordinate. This allows us to set *β*_max_ by *γ* + *f*_*i*_(*γ*) (see Supplementary Material for the closed formula of *β*_max_). Also, from the same fact, we can say that 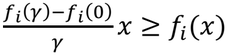 for all *x* ∈ [0, *γ*], implying

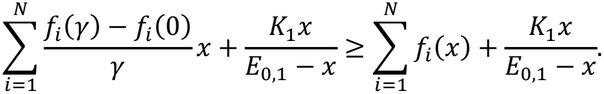

Then, the root *δ* of

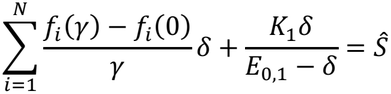

becomes a lower bound of the *C*_1_ coordinate. Therefore, we can set *β*_min_ by *δ* + *f*_*i*_(*δ*) (see Supplementary Material for the closed formula of *β*_min_).

#### Determination of linearization coefficients via minimax optimization

If *K*_*i*_ = *K*_1_, *f*_*i*_ is linear, so that *C*_*i*_ = (*E*_0,*i*_/*E*_0,1_)*C*_1_ holds exactly; we therefore assume *K*_*i*_ > *K*_1_ in the derivation below. Now we find the linearization coefficients *a*_*i*_, *b*_*i*_ that minimize the maximum linearization error

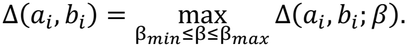

Here, Δ(*a*_*i*_, *b*_*i*_; *β*), the linearization error for given *β*, is defined by

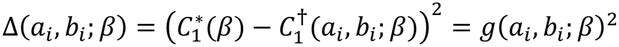

where 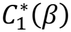 and 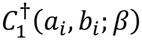 are the *C*_1_ coordinates of the intersections between 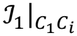 and 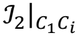 and between 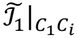 and 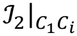. We start from the closed formula for 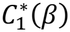 and 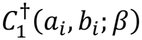 (see Supplementary Material for details)

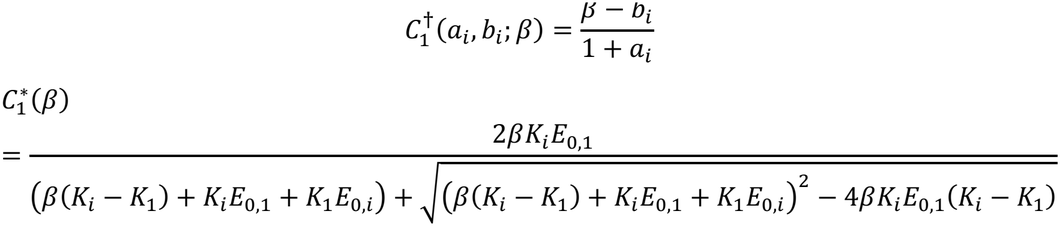

We can find that 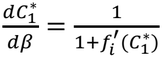 and 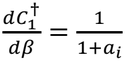 hold, and 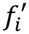 is increasing. For fixed *a*_*i*_, *b*_*i*_, *g* is concave and has only one critical point (local maximum) when 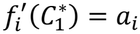; that is, the only local maximum of *g* is at

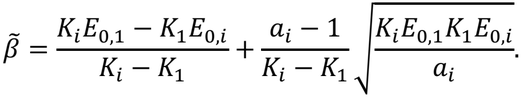

Hence, the maximum of Δ(*a*_*i*_, *b*_*i*_; *β*) can occur at either β_*min*_, 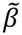, β_*max*_. We define 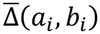 by

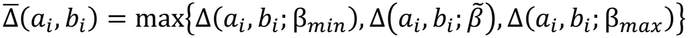

We can prove that argmin 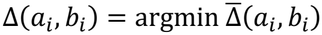 (see Supplementary Material for the proof), so we aim to find the minimizer of 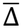. Using a convex optimization technique, we can prove that the minimum of 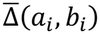 appears where

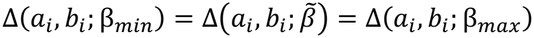

holds (see Supplementary Material for the proof). After determining the suitable sign pattern compatible with 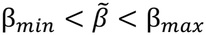 is 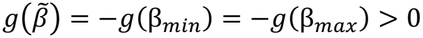, we finally figure out that 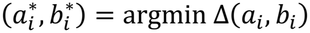 satisfies

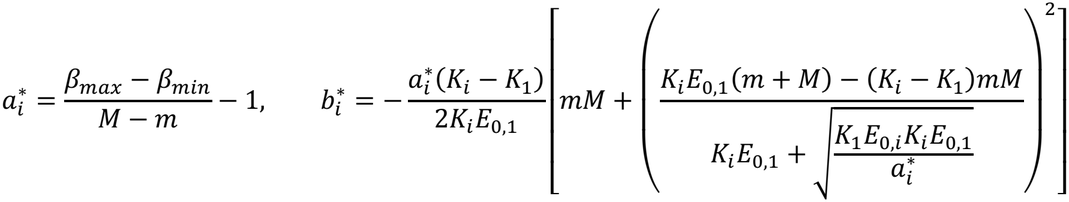

where 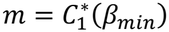 and 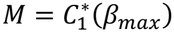 (see Supplementary Material for the derivation). These expressions do not divide by *K*_*i*_ − *K*_1_. In particular, when *K*_*i*_ = *K*_1_, *f*_*i*_ is linear and the linearization is exact, with 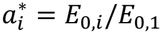 and 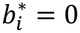. By plugging 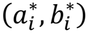 into the Eq. (1), we complete the derivation of NtQSSA.

### Applying NtQSSA to multiple enzyme-substrate systems with parallel pathways

When an enzyme produces several metabolites (Fig. 4), the *i*th enzyme has *n*_*i*_ parallel pathways, each of which forms its own complex *C*_*i,j*_ (*j* = 1, …, *n*_*i*_) with the Michaelis constant *K*_*i,j*_. Since these complexes share the same free enzyme and the same free substrate, the tQSSA equations become

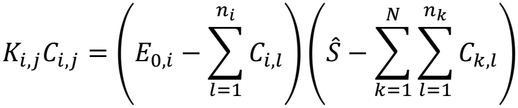

Because the right-hand side does not depend on *j, C*_*i,j*_ is proportional to 1/*K*_*i,j*_. Dividing each equation by *K*_*i,j*_ and summing over *j*, we find that the total complex concentration of the *i*th enzyme, 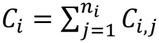, satisfies

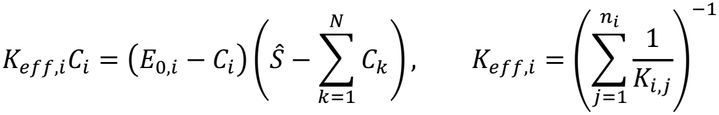

This has the same form as the tQSSA equation without parallel pathways, with *K*_*i*_ replaced by the effective Michaelis constant *K*_*eff,i*_. Therefore, we apply NtQSSA with *K*_*eff,i*_ in place of *K*_*i*_ (with *K*_*eff*,1_ = min_*i*_*K*_*eff,i*_) to obtain *C*_*i*_, and then recover each complex concentration and the product formation rate by

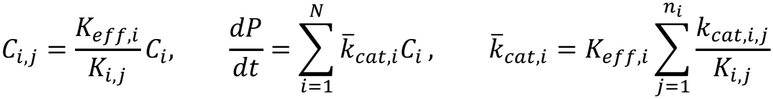

The other QSSA methods (sQSSA, summed tQSSA, and Besya-Rao) and the validity coefficients are applied to systems with parallel pathways in the same manner, by replacing *K*_*i*_ and *k*_*cat,i*_ with *K*_*eff,i*_ and 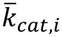 (see Supplementary Material for details).

### Conventional QSSA methods and their validity coefficients

All QSSA methods considered here, including NtQSSA, reduce the full model to a single ODE for the total unconverted substrate,

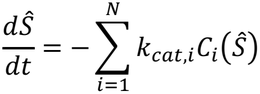

and differ only in how the complex concentrations *C*_*i*_ are expressed as functions of *Ŝ*. The same parameter values and initial conditions (*Ŝ*(0) = *S*_0_) were applied to every method, and the total product was recovered by *P* = *S*_0_ − *Ŝ*.

The sQSSA assumes that the substrate bound in complexes is negligible ( *C*_*_ ≈ *Ŝ*) and uses the Michaelis–Menten form for each enzyme. It is valid when the enzyme concentrations are small compared with *K*_*i*_ + *S*_0_, which we quantify by the validity coefficient *ϵ*_*s*_:

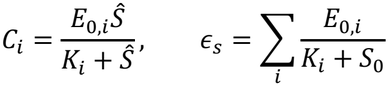

The summed tQSSA applies the single-enzyme tQSSA to each enzyme separately, ignoring the substrate bound to the other enzymes:

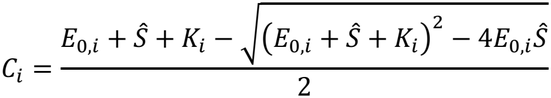

Its validity is quantified by the interpathway interaction coefficient *ϵ* derived below.

The approximation of Besya-Rao was originally proposed for multiple substrates competing for a single enzyme. We derived its counterpart for multiple enzymes sharing a single substrate through the same manipulation. The QSS condition *dC*_*i*_/*dt* = 0 gives 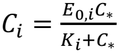, where *C*_*_ = *Ŝ* − ∑_*l*_ *C*_*l*_ is the free substrate. Replacing *C*_*_ in the denominator with *Ŝ* makes these relations linear in the complex concentrations, and solving them together with *C*_*_ = *Ŝ* − ∑_*l*_ *C*_*l*_ yields

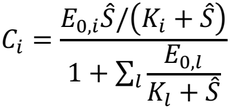

This replacement is accurate when the total complex concentration, which is bounded by min(*S*_0_, ∑_*i*_ *E*_0,*i*_), is small relative to the Michaelis constants. We therefore use the validity coefficient

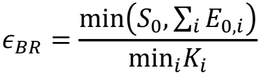

For systems with parallel pathways, *K*_*i*_ and *k*_*cat,i*_ in all the expressions above are replaced by *K*_*eff,i*_ and 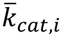, respectively.

### Derivation of interpathway interaction coefficient

We define the interpathway interaction coefficient *ϵ* by 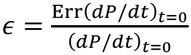. While the full tQSSA solves *K*_*i*_*C*_*i*_ = (*E*_0,*i*_ − *C*_*i*_)(*Ŝ* − ∑_*j*≠*i*_ *C*_*j*_ − *C*_*i*_), the summed tQSSA solves a simpler equation *K*_*i*_*C*_*i*_ = (*E*_0,*i*_ − *C*_*i*_)(*Ŝ* − *C*_*i*_). Let *h*(*A*) be the difference in the biologically meaningful solutions of *K*_*i*_*C*_*i*_ = (*E*_0,*i*_ − *C*_*i*_)(*Ŝ* − *A* − *C*_*i*_) and *K*_*i*_*C*_*i*_ = (*E*_0,*i*_ − *C*_*i*_)(*Ŝ* − *C*_*i*_). Then, we get

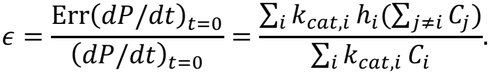

Applying Padé approximation to *h* and 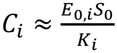, we can derive the validity condition of summed tQSSA as follows (see Supplementary Material for detailed derivation):

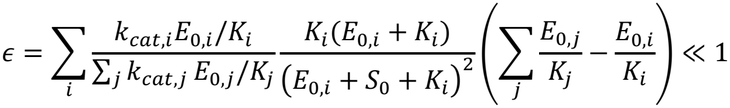

### Numerical simulations and AUC error

The full model was simulated from *S*(0) = *S*_0_, *E*_*i*_(0) = *E*_0,*i*_, and *C*_*i*_(0) = *P*_*i*_(0) = 0. Because only *K*_*i*_ and *k*_*cat,i*_ are available for each pathway, the association rate constant was set to *k*_*on,i*_ = 100 µM^−1^min^−1^ for all pathways so that the dissociation rate constant set by *k*_*off,i*_ = *k*_*on,i*_*K*_*i*_ − *k*_*cat,i*_ remains positive. The sensitivity to this choice was assessed by repeating the simulations of Fig. 4 with *k*_*on,i*_ ∈ [30,100, 300, 1000, 3000, 10^4^] *µM*^−1^*min*^−1^ (Fig. S4). All ODEs were solved with the LSODA method (scipy.integrate.solve_ivp; relative tolerance 10^−10^, absolute tolerance 10^−12^). The end time *t*_*end*_ was defined as the time at which 99% of the substrate had been converted to product in the full model (*P*_*full*_(*t*_*end*_) = 0.99*S*_0_), and the AUC error was defined as

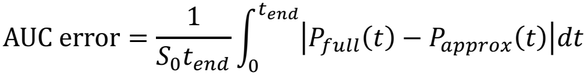

which was evaluated by the trapezoidal rule on 2,000 equally spaced time points in [0, *t*_*end*_]. Since 0 ≤ *P* ≤ *S*_0_, the AUC error is dimensionless and lies between 0 and 1.

For Fig. 3, three enzymes with identical *E*_0,*i*_ = *E*_0_ and *k*_*cat,i*_ = 1 min^−1^ were considered. The Michaelis constants were set by *K*_1_: *K*_2_: *K*_3_ = 1: 1/*c*: 1/*c*^2^ under the constraint ∑_*i*_ 1/*K*_*i*_ = 3/*K*_*ref*_ with *K*_*ref*_ = 5 µM. With this setting, both the total intrinsic clearance in the linear (low-substrate) regime, *k*_*cat*_*E*_0_ ∑_*i*_ 1/*K*_*i*_, and the total maximal velocity in the saturated (high-substrate) regime, 3*k*_*cat*_*E*_0_, are independent of *c*. Before applying NtQSSA, the enzymes were re-indexed in ascending order of *K*_*i*_ so that *K*_1_ = min_*i*_*K*_*i*_. *E*_0_ and *S*_0_ were each varied over 16 logarithmically spaced values from 10^−2^ to 10^2^ µM.

For Fig. 4, the *K*_*M*_ and *k*_*cat*_ values of the 14 drugs were taken from Tab. S1, with *E*_0,*i*_ set to the hepatic concentration of each enzyme (Tab. S1). *k*_*cat*_ was scaled by the intersystem extrapolation factor of each enzyme. Multiple metabolic pathways of the same enzyme were treated as parallel pathways using *K*_*eff,i*_ and 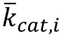. The initial drug concentration *S*_0_ was varied over 11 logarithmically spaced values from 10^−2^ to 10^2^ µM.

### Comparison with the exact tQSSA solution and computational cost

The exact tQSSA solution was obtained by solving the equation for *C*_1_, obtained by substituting *C*_*i*_ = *f*_*i*_(*C*_1_) into the conservation law, with Brent’s method on [0, *E*_0,1_) (relative tolerance 10^−15^), followed by three Newton steps. The complex concentrations of NtQSSA and the conventional QSSA methods were compared with this solution on 10,000 parameter sets drawn for each *N* ∈ {2, 3, 5, 10, 20}, with *E*_0,*i*_ ∈ [0.1, 10] µM, *K*_*i*_ ∈ [1, 100] µM, and *Ŝ* ∈ [0.1, 100] µM sampled log-uniformly. For each parameter set, the error was defined as the maximum over the *N* complexes of the relative error 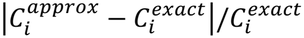 (Fig. S1).

For the computational cost (Fig. S2), 200 parameter sets were drawn for each *N* ∈ {2, 3, 5, 10, 20}, with *E*_0,*i*_ ∈ [0.1, 10] µM, *K*_*i*_ ∈ [1, 100] µM, and *Ŝ* ∈ [0.1, 100] µM sampled log-uniformly. NtQSSA was compared with numerical root-finding methods for the same equation for *C*_1_ : projected Newton’s method on [0, *E*_0,1_) started from either the a priori upper bound *γ* or *E*_0,1_/2 (stopped when the relative step size fell below 10^−13^), Brent’s method (relative tolerance 10^−13^), and bisection (relative tolerance 10^−12^). We also solved the *N*-dimensional tQSSA system directly with scipy.optimize.fsolve (initial estimate *C*_*i*_ = *E*_0,*i*_/2, tolerance 10^−12^). All methods were implemented in pure Python, and the run time of each evaluation was averaged over 20 repetitions on a system with 18 GB of RAM and an M3 Pro processor.

### Cathepsin network model and prediction of substrate degradation

#### Experimental data and network structure

We used the elastin and gelatin degradation time series reported by Ferrall-Fairbanks et al. [27] for individual cathepsins K, S, and L, their pairwise combinations, and the three-enzyme mixture. For each substrate and enzyme condition, we subtracted the fluorescence at time zero and converted the resulting signal to product concentration using a substrate-specific scaling factor. The initial concentrations were 714 nM for elastin and 1,282 nM for gelatin, with 33 nM of each cathepsin present. The predicted observable was the sum of the product concentrations generated by the three enzymes.

We based the model on the reduced network in Ferrall-Fairbanks et al. The network included degradation of the external substrate by all three cathepsins, Cat K autodigestion, degradation of Cat K by Cat S and Cat L, and spontaneous inactivation of Cat S and Cat L. We also retained the binding, dissociation, and catalytic steps for Cat K acting on active or inactive Cat L, using the same rate constants for both forms of Cat L. We initialized the retained reactions using the corresponding full-model estimates from Tables S1 and S2 of Ferrall-Fairbanks et al.

#### Quasi-steady-state reduction

For all simulations, we applied sQSSA to the complexes with the external substrate. We approximated its free concentration by the total unconverted concentration, given by the initial substrate concentration minus accumulated product. Each active protease pool included free protease and protease bound in quasi-steady-state complexes. The autodigestion complex counted twice in the Cat K pool because it contains two Cat K molecules. Catalysis by each of the three Cat K-targeting complexes removed one Cat K molecule. We integrated the Cat S and Cat L inactivation reactions and the complexes formed by Cat K with active or inactive Cat L explicitly in the slow ODE system.

Let *x* denote free Cat K and *y* the approximate free external substrate. Let *K*_*X*_ be the Michaelis constant for cleavage of the external substrate by Cat X (=L, S or K), and *L*_*X*_ the Michaelis constant for degradation of Cat K by Cat X. With *α* = 1 + *y*/*K*_*K*_, the Cat K balance becomes

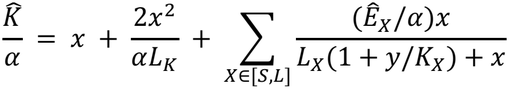

Here 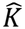 is the active Cat K pool and *Ê*_*X*_ is the active pool of Cat X. The right-hand side is strictly increasing for nonnegative *x*. In the fitting conditions (one-, two-cathepsin), the balance reduces to a quadratic when Cat K is the only enzyme targeting Cat K and to a cubic when one additional enzyme targets it.

#### Staged parameter estimation

We fitted both substrate datasets jointly in five stages. First, we fitted each cathepsin’s substrate-specific Michaelis constants and catalytic rates using its single-enzyme time series. We also fitted the Cat K autodigestion parameters and the Cat S and Cat L inactivation rates from their respective single-enzyme data. We then fitted the parameters for Cat S acting on Cat K using the K-S data, followed by the parameters for Cat L acting on Cat K and Cat K acting on active or inactive Cat L using the K-L data. Parameters estimated in earlier stages were held fixed. The S-L pair and K-S-L mixture were held out from fitting.

At each stage, we used bounded nonlinear least squares in log-parameter space with 20 starting points. The first used the published estimates clipped to the parameter bounds, and the remaining starts were sampled uniformly within the log-transformed bounds. We retained the solution with the smallest sum of the elastin and gelatin fitting losses. For each time series, the loss was the mean squared residual after dividing each residual by the absolute observed product concentration plus an offset equal to 10% of the largest absolute observed concentration in that series 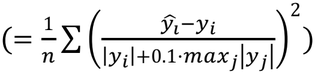. The offset was introduced to prevent observations with near-zero concentrations from receiving disproportionately large weights during parameter estimation. The slow ODEs were integrated with LSODA using relative and absolute tolerances of 10^−7^.

#### Prediction of the three-enzyme mixture

We simulated the held-out K-S-L condition for each substrate using the same fitted parameters and slow ODEs. The methods differed only in how they calculated the Cat K-targeting complexes. The network adaptations of sQSSA and summed tQSSA retained the isolated autodigestion solution and approximated the two cross-enzyme reactions independently. The Besya–Rao adaptation retained the autodigestion term and fixed the denominators of the cross-enzyme terms at the scaled Cat K pool. The autodigestion extension of NtQSSA retained the quadratic autodigestion term and used minimax linear approximations for the cross-enzyme terms. We also computed a numerical tQSSA reference by solving the shared Cat K balance by bisection. Whenever the estimated complexes exceeded the available Cat K pool, we scaled them proportionally and reconstructed the free enzymes from the pool balances.

We compared predictions with experimental product concentrations at the observed time points. For each substrate, the relative prediction error (expressed as a percentage) plotted in Fig. 5d was 100 times the square root of the error defined for parameter estimation.

## Data Availability

The kinetic parameters for the 14 drugs analyzed (Fig. 4) are provided in the accompanying ZIP file as Supporting Information. The experimental data for the proteolytic reaction network (Fig. 5) are available in the original publication by Ferrall-Fairbanks et al [27].

## Code Availability

The code used in this study is provided in the accompanying ZIP file and will be made publicly available on GitHub upon acceptance of the manuscript.

## Acknowledgement

This study was funded by Institute for Basic Science (IBS-R029-C3) (J.K.K.), National Research Foundation of Korea (NRF) (RS-2025-25397599) (H.Y., J.K.K.), and Korea Science Academy of KAIST (RFP20260313-00013) (J.K.K.). The funders played no role in study design, data collection, analysis and interpretation of data, or the writing of this manuscript.

## Author Contribution

Conceptualization by J.K.K. Methodology, formal analysis and software by S.Y., K.L. and J.K.K. Data curation by N.T.V., H.Y. Investigation by All authors. Supervision by J.C., S.K.K., H.Y. and J.K.K. Visualization and Drafting of initial manuscript: S.Y., K.L., and J.K.K. Writing – review & editing: All authors.

